# Who the batter was can be decoded from the pitcher’s motion: a machine learning analysis

**DOI:** 10.64898/2026.12.15.774392

**Authors:** Ryota Takamido, Chiharu Suzuki, Hiroki Nakamoto

## Abstract

A key unexplored issue in baseball pitching is how pitching movements vary across opposing batters. Although the execution of pitching motions is largely self-directed and has often been treated as a closed skill, accumulating evidence from previous studies suggests its dynamic nature in relation to opposing batter identities. Therefore, this study investigated how the pitching movement varies across different batters and how these variations are related to the resulting release parameters. Considering the complexity of pitcher–batter interactions under practical conditions and the lack of existing findings to establish specific hypotheses, we used machine learning techniques and conducted data-driven exploratory analyses. Analysis 1 involved developing and evaluating a machine learning model for classifying opposing batter identifiers (IDs) from pitching movement data. Analysis 2 examined the predictability of release parameters using movement information important for classifying batter IDs. These analyses were applied to the data collected during matchups between seven pitchers and 16 batters. The results revealed that (1) opposing batter IDs could be decoded from pitching motion data with an average accuracy exceeding 75% across the seven pitchers and (2) information useful for classifying batter IDs was distributed across various body joints and could explain variations in some release parameters to some extent (coefficient of determination, *R*² > 0.0). These findings suggest that the pitching movement has aspects of an open skill with variation associated with various factors, including the opposing batter, and provide a basis for further controlled experiments.

## 1. Introduction

In baseball, pitchers execute pitching motions under various conditions that continuously change throughout the game. Although the execution of pitching motions is largely self-directed and has often been treated as a closed skill [1,2], previous studies have shown that pitching movements can significantly change in response to various factors such as pressure or non-pressure situations [3], count [4], ground conditions [5], and fatigue [6,7]. Therefore, to understand the nature of pitching performance in realistic situations, it is important to investigate how pitching movement dynamically changes in response to variations in these factors, in addition to examining ideal pitching mechanics under controlled conditions.

Among various factors, the identity of the opposing batter is the most fundamental in real games. Throughout the game, pitchers repeatedly face different batters with different physiques, handedness, stances, hitting movements, and batting records. Each batter has a unique identity comprising these multiple factors.

In this context, evidence from previous studies suggests that pitchers engage in different physical and psychological interactions with opposing batters depending on their identities. Specifically, previous studies have shown that seeing others’ movements leads to changes in one’s own movements during the same motor task, whether consciously or unconsciously [8,9]. Although pitcher–batter interactions are asymmetric and resemble a leader–follower relationship [10], a previous study also suggested the causal effects of batters’ motions on pitchers’ motions [11]. From a more cognitive and psychological perspective, significant differences in pitching performance have also been reported, depending on whether the pitching target is human or non-human [12]. Furthermore, one’s own movement patterns change depending on how one interprets others’ movement intentions and what one predicts from these movements [13,14]. Finally, positive and negative impressions of opponents can change postural control in ways consistent with approach and avoidance, respectively [15,16]. Taken together, differences in stance or hitting movements among individual batters during pitcher–batter matchups, as well as differences in pitchers’ psychological attitudes toward them, are potential factors that may be associated with variations in pitching movements.

Although these factors are interrelated in complex ways and it is difficult to isolate the influence of each factor on pitching movement, it is still possible to examine whether pitchers execute different pitching movements when facing different batters from a holistic perspective. Because pitching outcomes can change substantially with slight variations in the release parameters [17,18], examining these aspects would be useful for understanding pitching performance in realistic situations.

However, despite the accumulation of evidence from these studies, our understanding of how pitching movement varies with the opposing batter remains limited. While most previous studies have focused on situational factors such as count and baserunners [3–5], few studies have examined whether pitchers execute different pitching movements when facing different batters. To our knowledge, only Yoon et al. [19] examined the effects of the handedness of the opposing batter on the pitching movement. However, the study did not distinguish between individual batters, restricted its analysis to kinematics at ball release, and did not specify whether batters actually swung. Therefore, it is necessary to measure pitching movements when pitchers face different batters under more realistic conditions and to conduct more detailed analyses to identify when and which motions differ across batters.

Based on this background, this study aimed to investigate how pitching movements vary when facing different batters under conditions in which pitchers repeatedly faced batters who actually swung at their pitches. The technical challenge in achieving the above objective lies in identifying which of the pitchers’ joints and which time points show differences across individual batters throughout the time series of the whole-body pitching movement. Because each pitcher–batter matchup may involve a different interaction that affects pitching movement at different time points and in different body regions, the resulting associations may be highly individualized and complex. However, the lack of relevant studies makes it difficult to establish clear hypotheses in advance.

Pattern analysis using machine learning (ML) techniques is a useful tool for addressing this technical challenge. While standard statistical analysis examines the associations among a limited set of variables in a top-down manner, these techniques learn rules for classifying patterns from input data in a bottom-up manner and can reveal when and where important information emerges. A previous study developed an ML model to predict pitch types using pitching motion data and investigated when and at which joints cues for prediction emerged throughout the time series [20]. In this study, we developed an ML model to decode individual batter identifiers (IDs) from pitching motion data and used it to identify temporally and spatially important information for distinguishing individual batters based on pitching motion. Furthermore, we developed another ML model to predict the release parameters of each pitcher using joint motions identified as important for classifying individual batter IDs. This allowed us to examine whether the information that contributed to the classification of batter IDs could also explain the variations in pitcher release parameters.

Although this study could not identify the specific batter characteristics or situational factors that influenced pitching movements during matchups, these approaches enabled data-driven hypothesis exploration for subsequent controlled experiments. The next section provides detailed information on the data collection experiment, procedures for dataset development, and the ML analysis conducted in this study.

## 2. Method

### 2.1 Overview of the analysis

Fig 1 presents an overview of the analyses conducted in this study. As shown in the figure, two main analyses were conducted. In Analysis 1, we examined whether a batter ID could be decoded from the pitcher’s motion data by training and testing an ML model (Fig 1(a)). If the pitching movement varies with individual pitcher–batter matchups, the batter ID can be decoded from the pitcher’s motion data. Conversely, if the pitcher’s movement remains consistent and robust, regardless of the batter and matchup situations, the classification accuracy would be close to chance. Using an ML model that can account for complex relationships among many variables, we can examine decoding possibilities based on the pitchers’ whole-body motion data.

**Fig 1.**
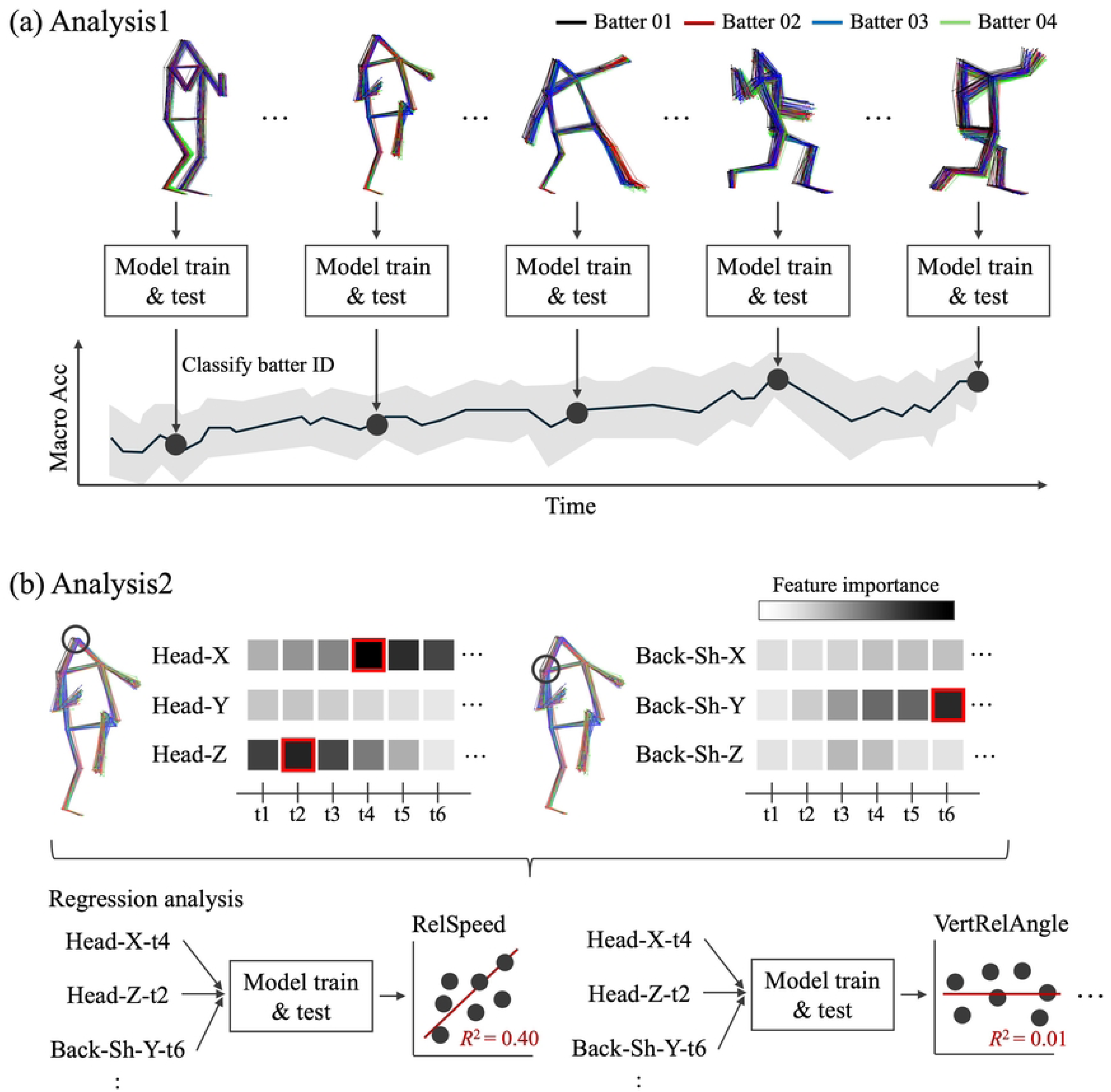
Overview of the analyses conducted in this study. (a) Analysis 1: Decoding batter ID from pitching motion data. (b) Analysis 2: Examining associations between informative joint positions of each pitcher and their release parameters.

In Analysis 2, we further explored which of the pitchers’ joints contributed to decoding the batter ID and examined the associations between their movements and the resulting release parameters (Fig 1(b)). While Analysis 1 used the pitchers’ whole-body motion data, Analysis 2 evaluated the classification accuracy using data from each joint coordinate in each time frame. This allowed us to obtain insights into when and at which body joints important information for classifying batter IDs emerges, that is, which joint motions vary markedly across batters. Furthermore, by training another ML model to predict the release parameters (e.g., release speed) using important joint features, we examined the relationships between them. Although this does not directly identify causal effects, it is useful for exploring the relationship between variations in pitching movement and changes in pitching performance in pitcher–batter matchup situations. By following a standard ML model training and testing framework, we assessed the ability of the model to predict unseen pitches.

Note that because of the limitations of the experimental procedure, it was difficult to completely disentangle situational factors (e.g., fatigue and familiarization with the experimental task) from the factors associated with the opposing batter in the data used in this study. Therefore, the central question of this study was whether batter ID could be decoded from the pitching movement in the presence of various situational factors at the time of each pitch, as in a real game.

### 2.2 Data collection experiment

To collect the data, an experiment was conducted with experienced pitchers and batters. In total, data collected from 23 male expert baseball players, comprising seven pitchers (six right-handed and one left-handed) and 16 batters (10 right-handed and six left-handed), aged between 19 and 23 years (mean ± standard deviation [SD]: height, 1.73 ± 0.06 m; weigh, 75.4 ± 7.9 kg; body mass index, 24.9 ± 1.7 kg/m²), were used in this study. All participants belonged to the same college baseball team and participated in regular baseball training and competitions. The participants were recruited between November 1, 2023, and December 1, 2023. The average number of years of experience in baseball was 12.8 ± 1.9 years. Each pitcher and batter was assigned an ID, and each pitcher was paired with four batters. Table 1 lists the matched pairs. Due to the relative numbers of pitchers and batters, some batters were matched with multiple pitchers, and the total number of pitches varied across matchups (Table 1). Data from one batter (the fourth batter faced by Pitcher 06) were excluded from the analysis because of an interruption caused by a hit-by-pitch incident. This study was approved by the Research Ethics Committee, Faculty of Engineering, The University of Tokyo (Approved number: KE23–48) and conformed to the principles of the Declaration of Helsinki. All the participants involved in this study provided written informed consent.

**Table 1.** Summary of the pitchers and batters included in the analysis. R and L in parentheses indicate right- and left-handed throwing or batting, respectively.

| Pitcher ID (R/L) | Batter ID (R/L) | Number of pitches | Number of valid pitches | Remarks |
|---|---|---|---|---|
| 01 (R) | 01 (L) | 23 | 23 | None. |
|  | 02 (R) | 17 | 17 |  |
|  | 03 (L) | 19 | 19 |  |
|  | 04 (R) | 18 | 18 |  |
| 02 (R) | 05 (R) | 16 | 16 | None. |
|  | 06 (L) | 19 | 19 |  |
|  | 07 (R) | 19 | 19 |  |
|  | 08 (R) | 14 | 14 |  |
| 03 (R) | 09 (R) | 21 | 21 | When facing the fourth batter, the pitcher shifted the position of their pivot foot toward third base during setup. As a result, this batter was easier to identify. |
|  | 10 (R) | 19 | 19 |  |
|  | 11 (L) | 15 | 15 |  |
|  | 05 (R) | 13 | 13 |  |
| 04 (R) | 12 (L) | 16 | 14 | None. |
|  | 13 (L) | 24 | 24 |  |
|  | 01 (L) | 20 | 19 |  |
|  | 14 (R) | 18 | 18 |  |
| 05 (R) | 10 (R) | 23 | 23 | None. |
|  | 02 (R) | 18 | 17 |  |
|  | 09 (R) | 17 | 17 |  |
|  | 04 (R) | 16 | 16 |  |
| 06 (L) | 15 (R) | 19 | 19 | A hit-by-pitch incident occurred during the experiment with the fourth batter, leading to the termination of the experiment. Therefore, the batter was excluded from the analysis. |
|  | 16 (R) | 16 | 16 |  |
|  | 12 (L) | 16 | 16 |  |
| 07 (R) | 01 (L) | 18 | 18 | For the second batter, changes in posture during the setup phase led to increased marker occlusion, resulting in a higher number of invalid data points. |
|  | 15 (R) | 22 | 6 |  |
|  | 16 (R) | 12 | 12 |  |
|  | 08 (R) | 12 | 12 |  |

In the experiment, one pitcher and one batter were instructed to face each other as in a real game until the batter had made ten swings, including swings without ball contact. To reduce the number of pitches and the risk of injury, the catcher kept the mitt fixed at the center of the strike zone in all trials, and the pitchers were instructed to throw fastballs toward that point. Therefore, in the subsequent analysis, we examined the variations in release parameters across fastballs thrown toward the same target location. The batters were instructed to swing at all pitches directed towards that location. Each batter repeatedly faced the pitcher until ten swings were completed, after which they were replaced by another batter.

No additional experimental controls were used to obtain data on the pitcher–batter interactions in a game-like situation. As only a limited number of reflective markers were available, each batter faced the pitcher repeatedly before being replaced by another batter. Therefore, it is worth noting that differences in pitching movement between batters may also reflect differences in fatigue or familiarization with the experimental conditions.

Regarding the detailed procedures, the pitchers and batters warmed up after receiving instructions, as in a regular game, and reflective markers were set up. Reflective markers were attached to the parietal region (head, HEAD), both sides of the acromion (shoulder, SH), lateral epicondyle of the humerus (elbow, EL), radial styloid process (wrist, WR), greater trochanter of the femur (hip, HIP), lateral condyle of the femur (knee, KN), heel (HE), and tops of the shoes (TO). Reflective markers were also attached to batters’ bodies, but the data were not used in the analyses. To standardize the labels for each body joint between right- and left-handed pitchers, the right-side joints of a right-handed pitcher are described as “back-(joint name)” or “B-(joint name),” while the left-side body joints are described as “front-(joint name)” or “F-(joint name),” and vice versa for the left-handed players.

The measurements were initiated after the markers were placed. When the pitchers performed the pitching movement, the position data of the reflective markers were measured at 250 Hz using 16 synchronized optical motion-capture cameras (16 Raptor-E and 16 Kestrel2200 cameras, Motion Analysis Corp., Santa Rosa, USA). In the motion-capture system, the coordinate system was defined with its origin at the center of the pitcher’s plate, the X-axis directed from first base toward third base, the Y-axis directed from the center of the pitcher’s plate toward the center of home plate, and the Z-axis aligned with the direction of gravity. Additionally, the release parameters of the pitchers, such as ball release velocity, were measured using a Trackman system (TRACKMAN, Vedbaek, Denmark).

### 2.3 Dataset development

Based on the collected motion-capture data of the pitcher and batter, the datasets for the ML analysis were generated as follows. First, a low-pass filter with a cutoff frequency of 13.0 Hz was applied to the motion-capture data. This cutoff was manually selected to avoid losing the features of rapid movement, particularly those around the ball release. Subsequently, the timing of the pitcher’s ball release was identified by detecting the time of the peak value of the back-wrist velocity of the pitcher [21], and the data were clipped from 2.0 s before ball release to the moment of release. This time window was selected to include the early movement phase, such as the pitcher’s leg lift. After extracting the data for the selected time window, we downsampled them from 250 to 100 Hz to reduce the time required for repeated training and testing of the ML model at every time point. Furthermore, the batter ID (Table 1) associated with each pitch was extracted as the label data. The data for the five release parameters were extracted from the Trackman data for each pitch: release speed (RelSpeed), vertical release angle (VertRelAngle), horizontal release angle (HorzRelAngle), release height (RelHeight), and release side (RelSide). RelSpeed represents the ball’s initial speed, VertRelAngle and HorzRelAngle represent its vertical and horizontal release angles, respectively, and RelHeight and RelSide represent the locations at which the ball leaves the fingertips.

As a result of this data processing, a dataset comprising motion data with dimensions of 200 time points (100 Hz × 2.0 s) × 45 variables (15 joints × three dimensions) × *N_p_* (number of pitches thrown by each pitcher), along with the corresponding batter ID and the values of five release parameters for each pitch, was developed for each pitcher.

### 2.4 Analysis

Based on the developed dataset, we conducted ML analyses as shown in Fig 1. Note that given the small number of pitchers included in this study, we avoid making strong generalizations from the analysis results; instead, we position this study as an exploratory investigation aimed at providing initial insights into variations in pitching movement during matchups with batters. Furthermore, as mentioned above, these analyses also included changes over time, such as fatigue and familiarization with the experimental task. Therefore, as a more conservative approach, we conducted the same analyses after removing trend components across trials. The results of these additional analyses are provided in supporting information (S1 File).

All analyses were performed in Python (version 3.13) in the Google Colaboratory environment, using scikit-learn (version 1.10.0) for model training and evaluation. The datasets and code used in our analyses, including the additional analyses presented in the supporting information, are freely available on GitHub (https://github.com/takamido/Batter_ID_decoding_analysis).

#### 2.4.1 Analysis 1: Decoding batter ID from pitching movement

In Analysis 1, we examined whether batter ID could be decoded from pitcher’s motion data (Fig 1(a)). A logistic regression model was adopted as the baseline for analysis. This choice was based on the following considerations: (1) its computational efficiency is sufficiently high to allow repeated model training and testing and (2) its classification performance for pitching motion data is comparable to that of more complex time-series models [20].

The logistic regression model was trained and tested for each pitcher using the pitching motion data at each time point as the input and batter ID as the output. This allowed us to obtain the classification accuracy for batter ID from the motion data of each pitcher at each time point. Model training and testing were conducted independently for each pitcher, and the dataset was randomly divided into training (80%) and test (20%) sets using stratified sampling to preserve the relative proportions of the batter classes. To account for randomness in the dataset splitting, model training and testing were repeated 20 times at each time point, resulting in 4,000 runs for each pitcher. For each repetition, the motion features were standardized using the mean and standard deviation of the training data, and the same transformation was applied to the test data. The logistic regression model was trained by minimizing the class-weighted cross-entropy loss with L2 regularization to account for class imbalances and reduce overfitting. The regularization parameter was set to *C* = 1.0. The model parameters were optimized using the limited-memory Broyden–Fletcher–Goldfarb–Shanno algorithm [22] with a maximum of 1,000 iterations.

Through this analysis, 20 test results were obtained at each time point for each pitcher. To account for the class imbalance in each pitcher’s dataset, the macro-averaged accuracy (Macro ACC) was adopted as the evaluation metric for these results. The mean and standard deviation of Macro ACC across 20 repetitions were calculated for each pitcher at each time point. Chance-level accuracy was defined as the reciprocal of the number of batter classes (25.0% and 33.3% for four or three classes, respectively).

Subsequently, to determine whether the decoding accuracy exceeded chance, we performed a cluster-based permutation test [23]. Specifically, the adjacent time points at which the mean Macro ACC exceeded the chance level were grouped into clusters. For each cluster, a cluster mass statistic was calculated as the sum of the differences between the observed classification accuracy and chance level across all time points within the cluster. To construct a null distribution, batter ID labels were randomly shuffled across trials and the same training and testing procedures as for the original model were repeated using the permuted labels. This permutation procedure was repeated 1,000 times, and a total of 4,000,000 model training and testing runs (200 time points × 20 repetitions × 1,000 permutations) were performed using shuffled datasets for each pitcher. For each permutation, the cluster mass statistic was calculated using the same procedure and a permutation-based *p*-value was calculated as the proportion of permuted cluster masses equal to or greater than the observed cluster mass.

The significance level was set at 0.05. Considering the individual differences in pitcher–batter interactions, this analysis was performed independently for each of the seven pitchers, and the overall significance level was adjusted using the Holm–Bonferroni method. As a result of this permutation analysis, time intervals containing clusters with decoding accuracy significantly above chance level and their corresponding cluster-mass statistics were obtained for each pitcher.

#### 2.4.2 Analysis 2: Associations between informative joint positions and release parameters

While Analysis 1 performed classification using the pitcher’s whole-body joint position data, in Analysis 2, we further explored which of the pitcher’s joints contributed to decoding the batter ID and examined the associations between their movements and the resulting release parameters (Fig 1(b)).

Specifically, we performed a classification analysis using individual joint position data for each time frame. For each pitcher, a logistic regression model was trained and tested using data from a single joint and axis at a time, selected from the whole-body time-series data comprising 200 time points × 15 joints × three axes. The training and testing procedures were identical to those used in Analysis 1. Consequently, the mean and standard deviation of Macro ACC at each time point were obtained for each axis of each body joint.

Based on the above test results, we extracted the informative joint data that contributed to the classification. First, joint axes and time points that exhibited a mean classification accuracy greater than the predefined threshold were identified. Although classification accuracy was expected to vary among pitchers, we set a uniform threshold of 0.50 for selecting informative joint movement data in this study. This threshold was set for practical purposes; however, from our observations, the following procedure allows similar features to be selected even when the threshold value varies to some extent (by around 0.10). For each feature, consecutive time points exceeding this threshold were grouped into intervals and the single time point with the highest classification accuracy within each interval was selected. When multiple groups were observed for the same joint axis, a time point was selected from each group only if the distance between their nearest boundaries was at least 1.0 s (100 time points). This criterion is based on the consideration of temporal dependencies arising from the inertia in body movements. Owing to this selection process, a dataset comprising the joint-axis information that contributed to the classification of the batter ID was reconstructed for each pitcher.

Subsequently, we examined whether the joints informative for decoding batter ID were associated with the release parameters of the pitcher. Specifically, we trained and tested an ML model to predict the pitcher’s release parameters using the selected informative joint features as inputs. If the pitcher’s release parameters are difficult to predict from information useful for decoding batter ID, this suggests that the release parameters are robust to variations in joint motions. Conversely, if they can be predicted, this suggests that part of the variance in the release parameters can be explained using cues common to batter ID classification. We examined the predictive performance of the model for unseen pitches using a standard ML model training and testing framework.

A random forest model [24] was adopted as the baseline model for this analysis based on its ability to predict continuous values and its computational efficiency. Separate random forest regression models were trained for each pitcher to predict the following five release parameters: RelSpeed, VertRelAngle, HorzRelAngle, RelHeight, and RelSide. Each random forest model consisted of 200 decision trees, with a minimum of two samples per leaf node. For each release parameter, the data were randomly divided into training (80%) and test (20%) sets, and this procedure was repeated 20 times using different data splits. The predictive performance on the test data was evaluated using the coefficient of determination (*R*²), and the means and standard deviations were calculated across 20 repetitions. *R*² was calculated as one minus the ratio of the sum of squared prediction errors to the total sum of squares of the observed test values. An *R*² value of 0.0 indicates predictive performance equivalent to predicting the mean of the observed test values. Increasing the number of repetitions could artificially increase the likelihood of obtaining a significant result in a standard one-sample test against 0.0. Therefore, we primarily focused on the release parameters of each pitcher for which the first quartile of *R*² exceeded 0.0, using this threshold only as a practical criterion for reporting the results. The feature importance scores were also calculated based on the mean decrease in impurity to quantify the relative contribution of each selected joint-axis feature to predicting the release parameters [25]. The scores were averaged over 20 repetitions.

## 3. Results

### 3.1 Analysis 1: Decoding batter ID from pitching movement

Figs 2 and 3 present the classification test results for each pitcher. Although the classification accuracy varied among the pitcher–batter matchups, the mean Macro ACC exceeded the chance level at all time points for each pitcher. The mean Macro ACC across all time points for Pitchers 01–07 was 0.76 ± 0.05, 0.68 ± 0.06, 0.83 ± 0.04, 0.81 ± 0.04, 0.83 ± 0.05, 0.85 ± 0.02, and 0.68 ± 0.07, respectively. The mean value across all pitchers was 0.77 ± 0.07. Cluster-based permutation tests showed significant clusters spanning all time points for all pitchers (adjusted *p* < 0.01). The cluster-mass statistics for the original dataset were 102.35, 86.12, 116.44, 112.58, 117.77, 103.64, and 87.38 for Pitchers 01–07, respectively.

**Fig 2.**
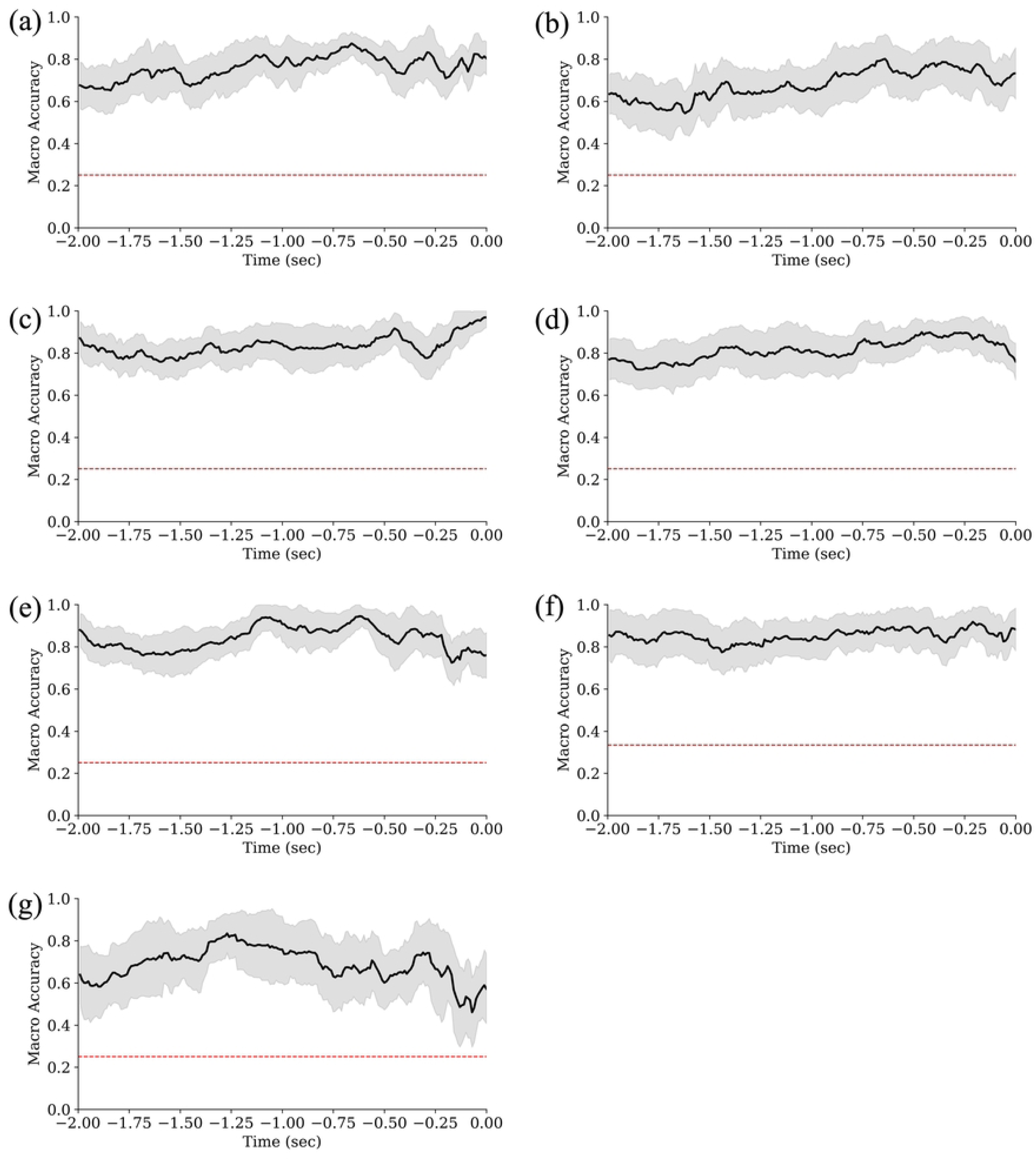
Classification test results for each pitcher. (a)–(g) Mean Macro ACC at each time point for Pitchers 01–07.

**Fig 3.**
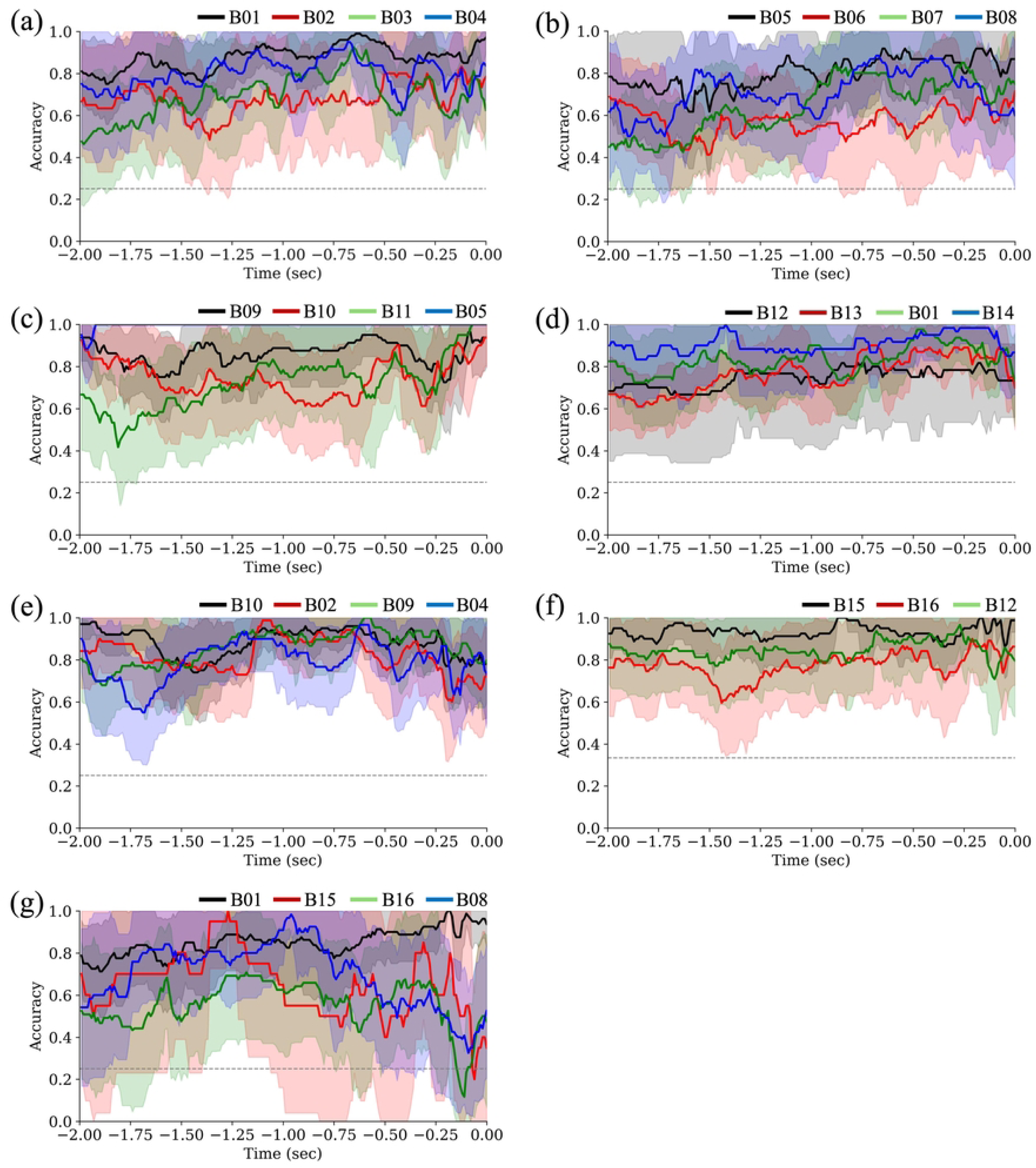
Classification results for each pitcher–batter matchup. (a)–(g) Mean Macro ACC at each time point for Pitchers 01–07.

These results suggest that the batter ID at the time of each pitch can be decoded from the pitcher’s motion data, with an average accuracy exceeding 75%. Fig 4 shows examples of overlaid stick figures, color-coded according to the opposing batter. Some pitchers exhibited marked changes in their pitching movements when facing different batters (Fig 4(a)), whereas others did not (Fig 4(b)). In addition, for some pitchers, changes in the pitching movement tended to involve slight shifts in the same direction across the entire body, rather than being localized to a specific body region (e.g., Fig 4(a)).

**Fig 4.**
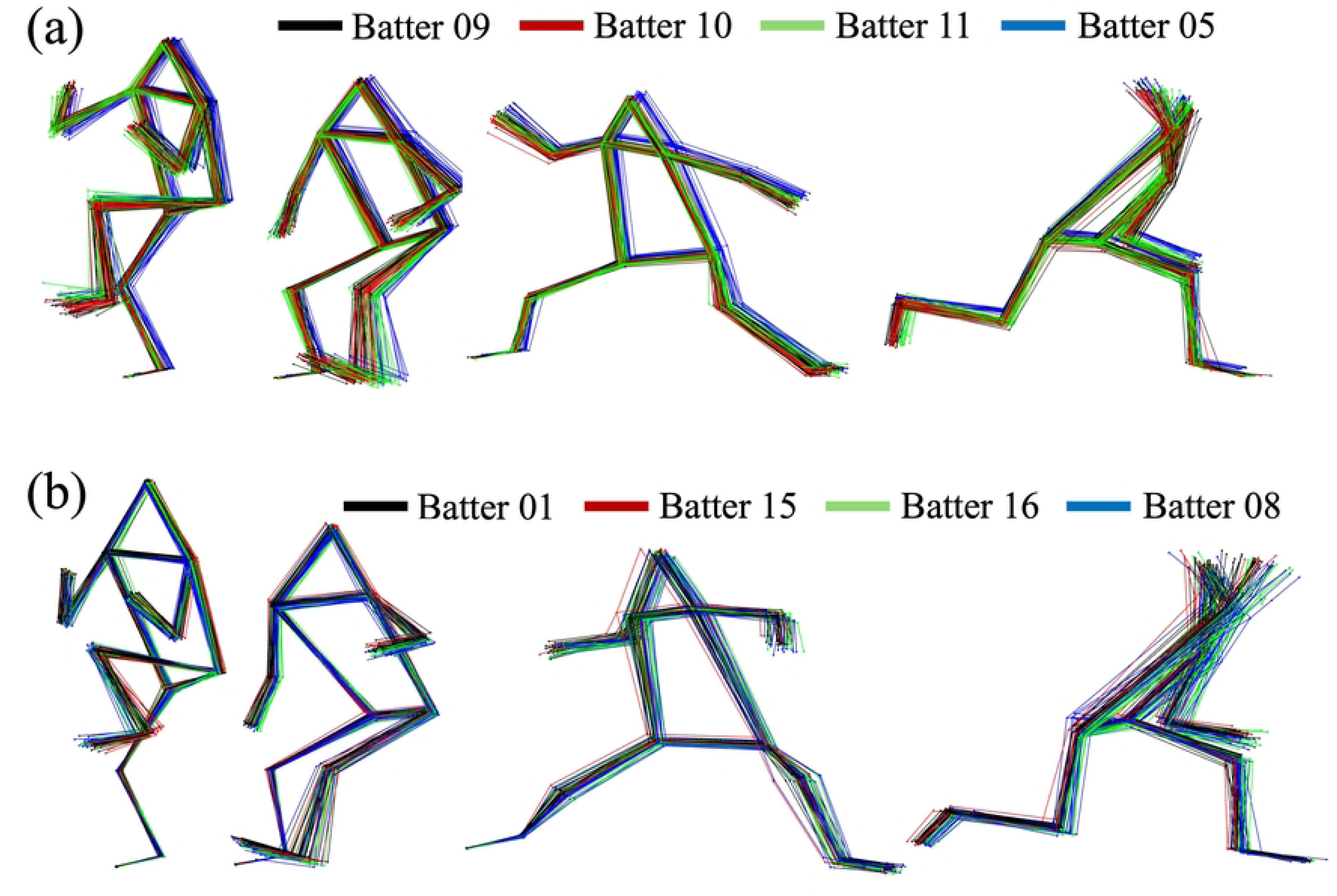
Stick figures of the pitching motion. Examples are shown for a pitcher with relatively high classification accuracy (a: Pitcher 03) and a pitcher with relatively low classification accuracy (b: Pitcher 07). Pitching movements at −0.80, −0.40, −0.20, and 0.0 s (ball release) are shown.

### 3.2 Analysis 2: Associations between informative joint positions and release parameters

As a result of classification using individual joint position data, 34, 35, 57, 39, 31, 45, and 30 combinations of joint axes and time points (for Pitchers 01–07, respectively) were extracted as informative features for classifying batter IDs. For most joint axes, there was at least one time point at which the classification accuracy exceeded 0.50.

Fig 5 shows a heat map constructed based on the mean classification accuracy at each time point. Although Fig 5 shows a representative example of one pitcher, heat maps for the other pitchers are provided in S2 File. As shown in the heat maps, the information that enabled batter ID classification with an accuracy above a certain threshold (Macro ACC > 0.50) was distributed both spatially and temporally throughout the pitching movement. Some body joints showed high classification accuracy from early time points (e.g., Fig 5, B-HIP-Z), whereas others showed increased accuracy during the later phases (e.g., Fig 5, F-TO-Y).

**Fig 5.**
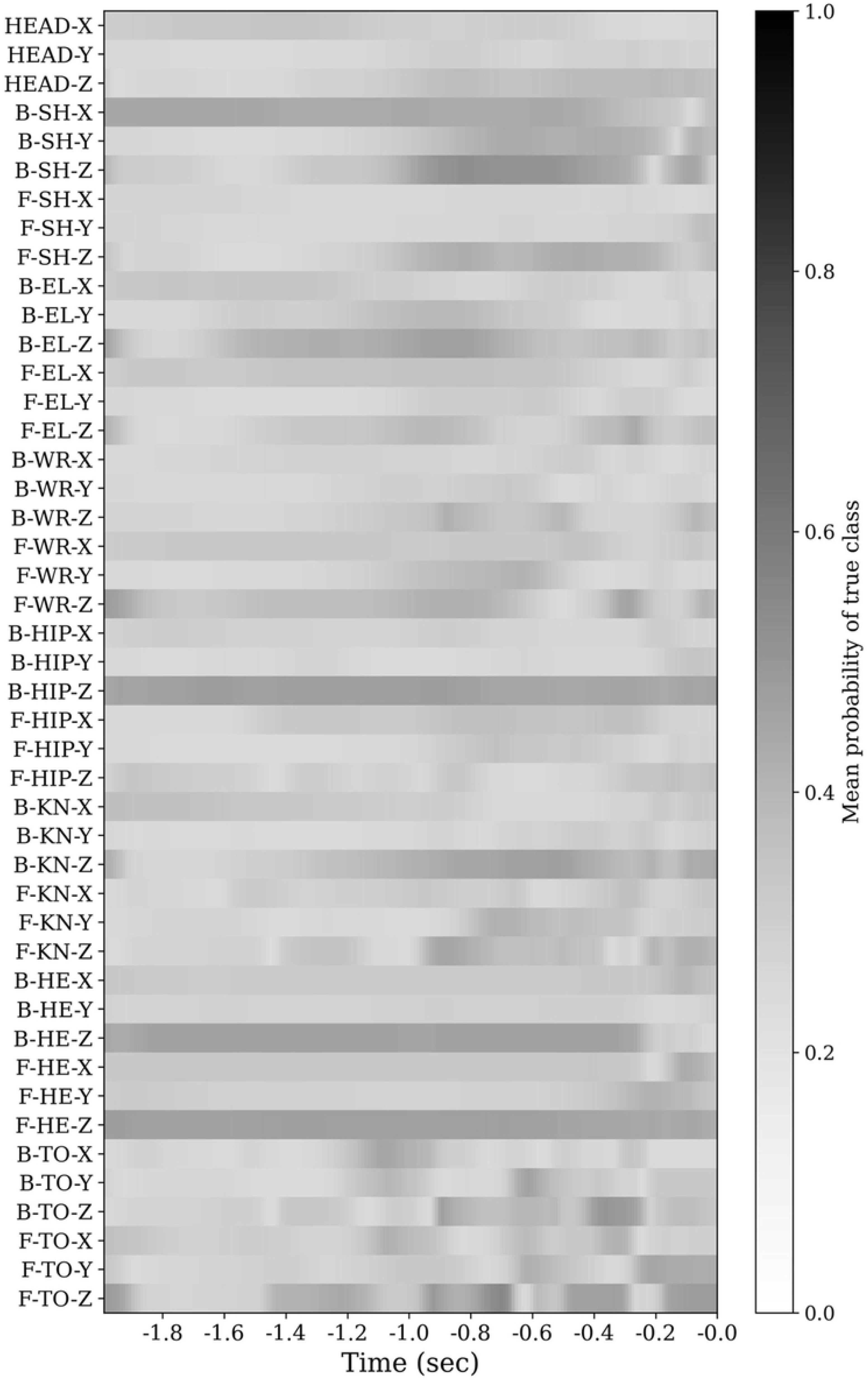
Heat map constructed based on the mean Macro ACC for batter ID at each time point. Data from Pitcher 05 are shown as an example.

Fig 6 shows the prediction test results obtained using the joint-axis information that contributed to decoding batter ID. Among the seven pitchers, the lower edges of the boxes exceeded the *R*² = 0.0 threshold for three, one, six, and five pitchers for RelSpeed, HorzRelAngle, RelHeight, and RelSide, respectively. Therefore, part of the variance in release parameters could be explained using cues common to batter ID classification. Release position parameters such as RelHeight and RelSide tended to show higher predictability. Table 2 lists the three most important features for predicting each parameter that exceeded this threshold. Fig 7 shows an example of the most important features of each release parameter, which are highlighted and enlarged in the stick figures.

**Fig 6.**
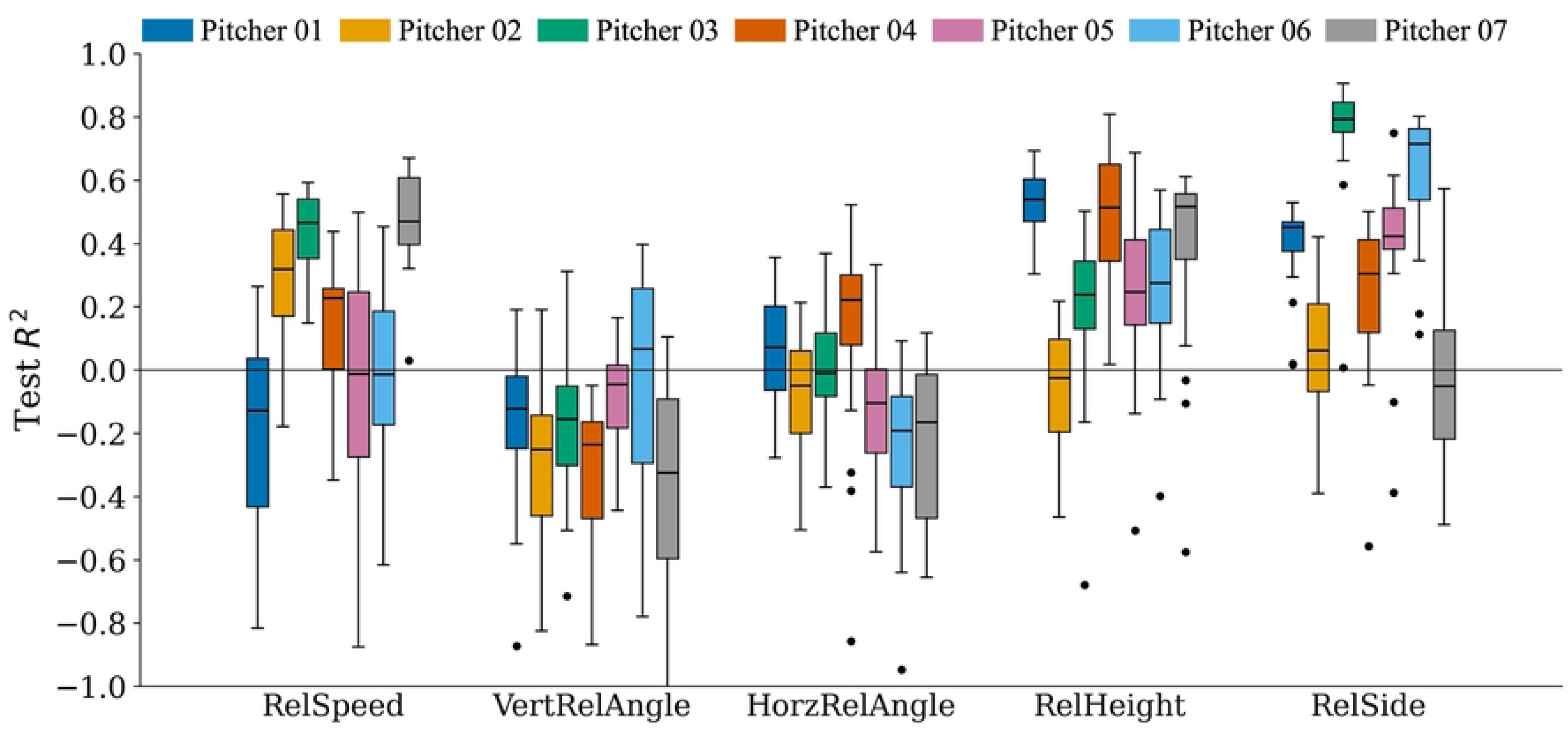
Release parameter prediction test results using the joint-axis information that contributed to decoding batter ID. The y-axis was restricted to the range from −1.0 to 1.0 for visualization; points outside this range are not displayed (13 out of 700 data points).

**Fig 7.**
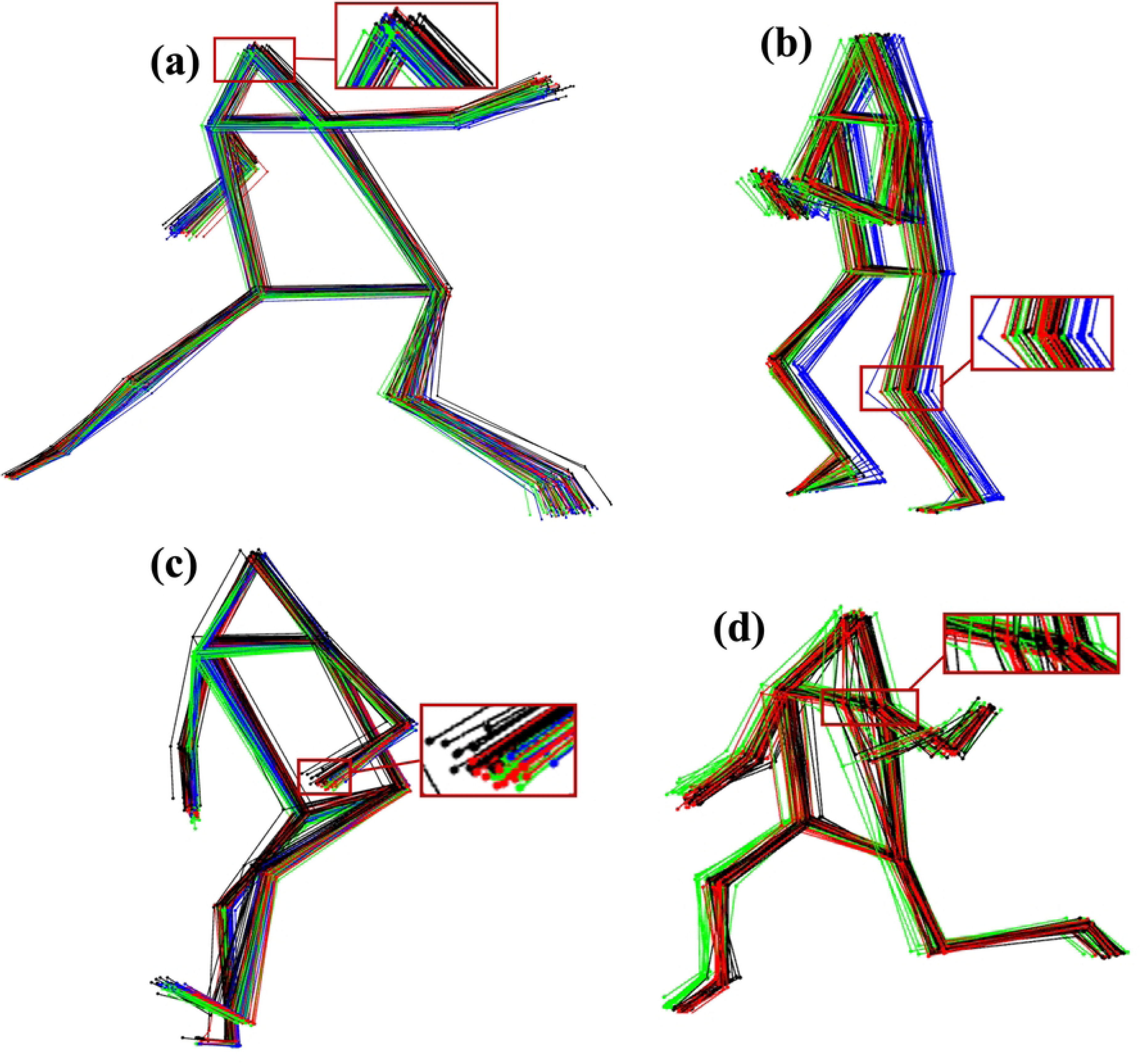
Examples of the body joints that contributed most to the prediction of each release parameter. (a) RelSide for Pitcher 01, (b) RelHeight for Pitcher 03, (c) RelSide for Pitcher 05, and (d) RelSide for Pitcher 06. Colors represent the opposing batters, with black, red, green, and blue corresponding to the first, second, third, and fourth batters, respectively.

**Table 2.** The three most important joint-axis features for predicting release parameters, shown only for pitcher and parameter combinations that exceeded the *R*² threshold. The accuracy values in the table represent Macro ACC for batter ID classification using the corresponding features. Time is expressed relative to ball release (0.0 s), with negative values indicating time points before release.

| Pitcher ID | Parameter | Joint axis | Time (s) | Accuracy | Feature importance |
|---|---|---|---|---|---|
| 01 | RelHeight | F-HIP-Z | -0.02 | 0.55 | 0.38 |
|  |  | B-SH-Z | -0.02 | 0.54 | 0.28 |
|  |  | B-HIP-Z | -0.95 | 0.72 | 0.03 |
|  | RelSide | HEAD-X | -0.27 | 0.50 | 0.12 |
|  |  | F-KN-Z | -0.03 | 0.55 | 0.11 |
|  |  | F-HE-Z | -0.25 | 0.87 | 0.11 |
| 02 | RelSpeed | F-HIP-Z | -1.98 | 0.69 | 0.13 |
|  |  | B-SH-X | -1.50 | 0.52 | 0.12 |
|  |  | B-EL-Y | -0.09 | 0.60 | 0.10 |
| 03 | RelSpeed | B-TO-Y | -0.14 | 0.70 | 0.19 |
|  |  | F-TO-Y | -0.14 | 0.73 | 0.09 |
|  |  | F-KN-Z | -1.94 | 0.69 | 0.09 |
|  | RelHeight | F-KN-Z | -1.94 | 0.69 | 0.16 |
|  |  | F-EL-Z | 0.00 | 0.68 | 0.10 |
|  |  | F-TO-Y | -0.14 | 0.73 | 0.08 |
|  | RelSide | F-TO-Z | -0.01 | 0.80 | 0.11 |
|  |  | F-EL-X | -0.10 | 0.65 | 0.04 |
|  |  | B-WR-X | -0.01 | 0.72 | 0.04 |
| 04 | HorzRelAngle | B-HIP-Y | -0.36 | 0.56 | 0.16 |
|  |  | B-HE-Y | -0.23 | 0.51 | 0.14 |
|  |  | B-WR-X | -0.18 | 0.62 | 0.05 |
|  | RelHeight | B-WR-Z | 0.00 | 0.51 | 0.27 |
|  |  | B-HIP-Z | -0.03 | 0.62 | 0.17 |
|  |  | B-EL-Z | -0.02 | 0.56 | 0.11 |
|  | RelSide | B-WR-Y | -0.33 | 0.55 | 0.20 |
|  |  | B-KN-Y | -0.32 | 0.52 | 0.13 |
|  |  | B-HIP-Y | -0.36 | 0.56 | 0.09 |
| 05 | RelHeight | F-WR-Z | -0.28 | 0.58 | 0.23 |
|  |  | B-HIP-Z | -0.01 | 0.67 | 0.18 |
|  |  | F-EL-Z | -0.29 | 0.60 | 0.07 |
|  | RelSide | F-WR-Y | -0.60 | 0.52 | 0.20 |
|  |  | B-HIP-X | -0.15 | 0.51 | 0.16 |
|  |  | F-WR-X | -0.81 | 0.51 | 0.15 |
| 06 | RelHeight | B-WR-X | -0.46 | 0.65 | 0.11 |
|  |  | F-HE-Z | -0.08 | 0.58 | 0.07 |
|  |  | B-HE-X | -0.03 | 0.66 | 0.06 |
|  | RelSide | B-SH-X | -0.03 | 0.64 | 0.27 |
|  |  | F-SH-X | 0.00 | 0.62 | 0.21 |
|  |  | F-HIP-Z | -1.86 | 0.83 | 0.07 |
| 07 | RelSpeed | F-HE-Z | -0.25 | 0.68 | 0.21 |
|  |  | B-KN-Z | -1.18 | 0.75 | 0.21 |
|  |  | F-TO-Z | -0.01 | 0.71 | 0.09 |
|  | RelHeight | B-SH-Z | 0.00 | 0.50 | 0.58 |
|  |  | F-SH-Z | -0.34 | 0.64 | 0.09 |
|  |  | B-EL-Z | -1.33 | 0.52 | 0.05 |

As shown in Table 2 and Fig 7, although the B-WR at 0.00 s was most proximal to the ball release, the temporal and spatial locations of the features contributing to the prediction varied. As discussed later, this may be related to the complexity of temporal chains and spatial coordination patterns in the whole-body pitching movement. Therefore, rather than interpreting these features alone as directly associated with the release parameters, it may be more appropriate to regard them as representative components of changes in whole-body movement patterns.

## 4. Discussion

First, we discuss what is directly supported by the results. Overall, the following findings were common among the seven pitchers who participated in this study. (1) The pitching movement exhibited dynamic trial-to-trial variations rather than simply repeating a stable pattern; these variations showed some degree of directionality and systematicity (i.e., pattern), allowing the opposing batter ID to be decoded. (2) Information that enabled batter ID classification with an accuracy above a certain threshold (Macro ACC > 0.50) was distributed both spatially and temporally throughout the pitching movement. (3) Some of this information also had predictive value for pitchers’ release parameters (*R*² > 0.0). In the following, we discuss the possible interpretations of each of these findings from multiple perspectives.

An important question regarding the first point is what causes variations in the pitching movement. Although it was difficult to identify a single factor under the experimental conditions used in this study, it is worthwhile to comprehensively list the possible contributing factors. First, the most skeptical interpretation is that the pitching movement is affected by factors such as fatigue, independent of the opposing batter. As shown in previous studies [7,26,27], even skilled athletes exhibit variations in movement owing to these factors. Although similar results were obtained in the supplementary analysis (S1 File) even after removing the linear trends with respect to the trial number, we cannot rule out the possibility that these factors had nonlinear effects, such as U-shaped trends. Furthermore, the pitchers may have repeatedly adjusted their movements based on the outcomes of their preceding pitches. This internal information-processing loop leads to adaptation or learning under experimental conditions [28,29], independent of the opposing batter.

Bearing these points in mind, we discuss the batter identities that may influence pitcher movements. First, as reported in a previous study, the handedness of the opposing batter may influence the pitching movement [19]. For example, pitchers may unconsciously fear hitting a batter with a pitched ball, causing their release points to shift away from the batter’s body. Similarly, the batter’s position within the box, such as whether the batter stood closer to or farther from home plate, may also be a potential factor. Furthermore, information such as the outcomes of preceding at-bats may also have influenced pitching movements. Although the pitchers were not instructed to get batters out during the experiment, they may have unconsciously sought to avoid allowing hard contact, which may have been reflected in their movements. Finally, the psychological impressions of the opposing batter may have influenced the pitching movement. As shown in previous studies [30,31], attitudes toward the target of a movement can alter human movement patterns. As the matchups in this study were between teammates, differences in the psychological impressions of individual opponents may have had a substantial influence on the results.

In practical game situations, these factors are likely to collectively influence pitching movement. Therefore, considering the results of this study and the above discussion, it may be appropriate to view pitching as an open skill requiring adaptation to these factors.

Furthermore, the second finding suggests that variations in the pitching movement are not limited to specific body regions but extend throughout the entire movement, both spatially and temporally. This may be due to the complex whole-body movement characteristics of pitching. The pitching movement involves a complex kinetic chain [32] that extends over a long period from leg lift through forward weight transfer to arm swing. Therefore, variations in a particular body region at a given time may propagate to adjacent and distant joints, eventually leading to changes in the whole-body coordination patterns. Indeed, a previous study showed that small variations in movement initiation could explain the differences in the subsequent temporal evolution of the entire pitching movement [33]. Although most previous studies have examined the effects of fatigue and situational factors on pitching movements by focusing on specific phases or body regions (e.g., [7,19]), future studies may need to examine how these factors affect whole-body coordination patterns.

Finally, the third finding suggests a relationship between these variations in pitching movement and the resulting release parameters. Among the release parameters, release position parameters, such as RelSide and RelHeight, showed particularly high prediction accuracy when using joint-axis information important for classifying batter IDs. In contrast, the angular parameters considered particularly important for pitching locations [17,18] showed low predictability in the analysis. Therefore, such predictable changes in the release parameters may have only a small effect on pitching performance. However, given that the hitting outcomes can change even with slight differences in the impact point [34,35], these small changes in the release positions may also play a critical role in practical situations. Because batters were allowed to hit the ball, the precise ball arrival positions were not measured in this study. This aspect should be examined in detail in future studies.

Regarding the body regions used to predict the release parameters, the ML model also placed importance on the motions of the trunk, lower limbs, non-throwing arm, and throwing arm (Table 2). As discussed above, because changes in the pitching movement involve whole-body coordination, variations in release parameters can also be predicted from the movements of body regions other than the throwing arm. Although throwing-arm motions appear to directly determine the release parameters, they also exhibit large trial-to-trial variability. Therefore, the model may have relied on less noisy information, such as trunk and lower-limb motions, for prediction (Fig 7).

This study has several limitations that suggest directions for future research. First, the sample size was small. Although some findings were common to the seven pitchers who participated in this study, it is appropriate to regard these results as exploratory cases to avoid overgeneralization. Moreover, the experimental conditions and controls have some limitations. In this study, the effects of fatigue and familiarization could not be disentangled from batter ID, and factors such as the opposing batter’s physique and handedness were not controlled. Future studies should control for these batter characteristics using techniques such as virtual avatars (e.g., [36]) and examine causal effects through experiments focusing on a single candidate factor. At the same time, it may also be important to further investigate these findings in practical game situations using ML techniques, such as skeleton recognition from game videos (e.g., [37]). Finally, as this study focused on collegiate baseball pitchers, it is necessary to examine the characteristics of variations in pitching movements at other competitive levels. More skilled athletes may exhibit consistent movements regardless of the opposing batter or situational factors, or they may also exhibit movement variations but still achieve stable outcomes.

## 5. Conclusion

In conclusion, the findings of this study suggest that pitching movements during matchups with batters exhibited dynamic trial-to-trial variations rather than simply repeating a stable pattern. These variations showed some degree of directionality and systematicity, allowing the opposing batter ID to be decoded from them. Although the causal relationships require further investigation, the joint-axis information, which is important for decoding batter IDs, also explained the variations in some release parameters. These findings suggest the importance of viewing pitching movement as an open skill and examining the various factors that contribute to its variation. To our knowledge, this study is the first to investigate in detail how pitching movements vary across different batters and how these variations relate to the resulting release parameters. This provides a basis for follow-up controlled experiments and for understanding pitching performance in practical game situations.

## Acknowledgments

The data used in this study were captured at the Sports Performance Research Center of the National Institute of Fitness and Sports, Kanoya (NIFS SPRC). The authors thank the members of the NIFS SPRC and NIFS for their technical assistance with the experiments.

## Supporting information

S1 File. Additional analyses after removal of linear trends across trials.

S2 File. Heat maps of batter ID classification accuracy for the remaining pitchers.

